# The “Crisis” in Detecting Correlated Evolution in Discrete Characters

**DOI:** 10.64898/2026.12.21.775677

**Authors:** Jack da Silva

## Abstract

It has been argued that a method commonly used to detect correlated evolution in discrete characters is biased when applied to scenarios that constitute phylogenetic pseudoreplication. These are Darwin’s scenario, in which states of two characters are inferred to change on the same branch of a tree, and the unreplicated burst scenario, in which the state of the dependent character is inferred to change on multiple branches of a clade defined by an ancestral state change in the independent character. It is argued here that these scenarios do constitute pseudoreplication for methods that count events, such as regression, but not for Pagel’s method, which uses a continuous-time Markov chain model to estimate character state transition rates. The validity of Pagel’s method is demonstrated empirically for Darwin’s scenario using amniote traits. For the unreplicated burst scenario, Pagel’s method is shown to not be biased the burst of eusociality in the Hymenoptera when testing for its dependence on haplodiploidy. Regression methods may fail to detect correlated evolution under these circumstances because they do not incorporate informative state transition rates. Therefore, there is no crisis in the detection of correlated evolution in discrete characters.

## The crisis

Several authors have recently alluded to a crisis in our ability to use phylogenetic comparative methods to detect correlated evolution between discrete phenotypic characters ^1–4^. Since such methods are used to address a wide variety of questions in evolutionary biology, there is some urgency to resolve this crisis. For example, this uncertainty has recently led to studies reaching opposite conclusions regarding the long-debated relationship between haplodiploidy and eusociality ^5–7^.

The focus of the concern is a commonly used method to test whether the evolution of one binary character is dependent on the state of a second binary character across a phylogeny ^8^. Pagel’s method uses a continuous-time Markov chain model to estimate transition rates of character states contingent on a phylogeny. A model in which state transitions in the two characters are independent is compared to one in which they are dependent. The concern is that Pagel’s method detects correlated evolution between characters under two extreme scenarios that are argued to not provide evidence of correlation. The first is “Darwin’s scenario” ^2^, where a state of one character is coincident with a state of a second character across all species of one clade, and the pattern is not replicated elsewhere in the phylogeny. This is inferred to mean that there was a single transition in each character on the same ancestral branch of the clade. The example often used to depict this scenario is the inferred coincident evolution of hair and milk (or three middle-ear bones) in the ancestors of mammals but not in other amniotes ^1–3^. The name of the scenario derives from Darwin cautioning against inferring a causal connection between the evolution of characters with this pattern ^2^. The second is the “unreplicated burst scenario” ^2^, in which one character state occurs in some species of a clade for which all species exhibit a single state for a second character, again with this pattern not being replicated elsewhere in the wider phylogeny. This pattern is inferred to mean that a state change in one character occurred on the root branch of the clade and that subsequent state changes occurred in the second character on multiple branches within the clade. An example of this scenario is the frequent evolution of eusociality in the haplodiploid insect order Hymenoptera (sawflies, wasps, ants, and bees).

### Phylogenetic pseudoreplication

Both scenarios are considered problematic because they are cases of pseudoreplication. Pseudoreplication is fundamentally a lack of replication of the treatment in an experiment, that is, a single experimental unit per treatment but multiple measures per unit ^9^. This experimental design does not permit a test of the treatment’s effect on a response variable because any difference in response between treatment and control may be attributed to any difference between the single treatment unit and the control. More formally, pseudoreplication does not permit a test of whether the among-group (between treatment and control) variance is significantly larger than the within group (among experimental units) variance in inferential statistical analyses, such as analysis of variance and regression. This usually leads to the exaggeration of any true difference between groups.

Pseudoreplication is the problem addressed by phylogenetic regression and similar methods used in phylogenetic comparative studies to correct for the non-independence (correlation) of species or other taxa due to their phylogenetic relationships. The relationship between phylogenetic non-independence and pseudoreplication is most easily seen for discrete characters. For example, the unreplicated burst scenario is analogous to multiple measures for a single experimental unit, and is a special case of “pseudoreplication within lineages” ^5,10^. This framing of the unreplicated burst scenario states that the multiple inferred state transitions in one character following a single inferred transition in the other are analogous to multiple measures from a single treatment unit and are therefore pseudoreplicates. The frequent evolution of eusociality within the Hymenoptera has been used as an example of pseudoreplication in tests of evolutionary correlation between ploidy and sociality in insects ^5,10^.

### Regression methods

Ordinary least squares (OLS) regression assumes that the residuals (differences between observed and predicted values) are independently and identically distributed with a normal distribution. That is, there is no covariance between residuals (and thus between trait values). Phylogenetic regression accounts for the covariance in trait values, and hence in residuals, arising from phylogenetic relationships. Phylogenetic generalised least squares, a modification of generalised least squares, is a widely used regression method that assumes the variance of trait evolutionary change along the branches of a phylogeny is constant (OLS assumes constant variance among trait values), known as a constant variance random walk or Brownian motion model ^11,12^. The covariance due to phylogeny is estimated as the product of the constant variance and the sum of shared branch lengths between each pair of species. The phylogeny is then transformed by multiplying the internal branch lengths by a constant, *λ*, estimated by maximum likelihood to make the trait values best fit a Brownian motion model ^13^. This transformation allows generalised least squares regression to test for a relationship between traits given the assumption of Brownian motion evolution. Other transformations may be applied to account for departures from a pure Brownian motion model of evolution or for variation in evolutionary rates within and among lineages ^13,14^. Notably, this approach requires a rooted tree with which to estimate trait variances, as these are proportional to the path length from a terminal node to the root node, and to estimate covariances because they are proportional to the path length between terminal taxa that does not include the root node. And, of course, pseudoreplication within a lineage requires the identification of clades, which can only be defined for a rooted tree. However, although phylogenetic regression methods adequately correct for phylogenetic pseudoreplication in continuous characters, they do not utilise the phylogenetically informative rates of state change of discrete characters.

### Pagel’s method

A different approach is commonly used to test for coevolution between a pair of binary characters. In the Markov process used by Pagel ^8^, the probability that a character changes state (transitions) over time *t* is dependent entirely on its initial state, at the beginning of the time period; earlier states in its history have no bearing on the transition. Rates of character state transition are then estimated using maximum likelihood to find the best fit to the character states of the terminal taxa. As such, transition rates are estimated that explain the phylogenetic covariance of trait values. In this sense, there is no correction required for phylogenetic covariance since that is what the method attempts to explain. Adding a second character to test for an effect of its state on the transition rates of the first character does not generate pseudoreplication, as rates are being estimated, not counted: a high transition rate may cause multiple transitions, but this is a consequence of the transition rate, not pseudoreplication. This may be demonstrated by combining the two binary characters into a single four-state character and estimating rates of transition between the four possible states. In this case, a pattern in the rates may be compared to one in which all rates are the same or symmetrical (same rate in both directions between a pair of states). Another indication that Pagel’s method is not subject to the problem of pseudoreplication is that the method does not require a rooted tree since the states assigned to internal nodes of the tree are probabilistic. In contrast, as noted above, the identification of pseudoreplication within a lineage requires a rooted tree. In addition, Pagel’s method has the important advantage that it allows tests of causal direction in terms of transitions in one character being dependent on the state of the other, while regression methods permit only tests of correlation, the dependent variable being imposed by the investigator.

### Overview

Here, I argue that Pagel’s test for the correlated evolution of discrete characters is not biased by either Darwin’s scenario or the unreplicated burst scenario since the problem of pseudoreplication does not apply to this method. I use familiar examples from amniote evolution to show that Darwin’s scenario likely indicates functional relationships even for what initially appear to be unrelated characters. For example, hair and mammary glands show coincident origins in stem mammals because these traits are functionally related, as indicated by paleontological, anatomical, and physiological evidence and reasoning. I also construct a composite dated phylogeny of the insects to examine the most notorious case of pseudoreplication within lineages, that of the evolution of eusociality in the Hymenoptera. Existing large species-level trees of insects show some inconsistencies with accepted topologies among taxonomic orders and of taxonomic families within orders. The composite tree strikes a balance between incorporating accepted topologies and maximising the number of species for which the necessary data are available. Using this tree, I show that excluding the Hymenoptera has no qualitative effect on the dependence of transitions to eusociality on haplodiploidy. Phylogenetic regression methods correct for pseudoreplication but do not utilise phylogenetically informative state transition rates of discrete characters, whereas Pagel’s method of estimating and comparing state transition rates avoids the problem of pseudoreplication altogether. The apparent crisis in the detection of correlated evolution between discrete characters is of our own making.

## Darwin’s scenario

The statistical argument against Darwin’s scenario providing evidence for correlated evolution comes down to it representing an “evolutionary sample size” of *n* = 1 ^3^. That is, a test of correlation that disregards phylogenetic information would count every species in the clade as evidence for correlation, whereas a method that counts independent evolutionary events would count a single data point. In a sense, Darwin’s scenario is not a statistical problem at all; the inferred coincident transitions in two characters on a phylogeny may simply be noted as being consistent or inconsistent with the hypothesis but not provide a formal test. This approach, however, ignores information in the form of state transition rates. In contrast, Pagel’s method can test for the dependence of rates between the two characters even with Darwin’s scenario.

### Amniote traits

The argument against applying Pagel’s method to Darwin’s scenario may be explained using the coincident evolution hair and milk. The argument is that since both traits may be confounded by other traits that are unique to mammals (e.g., three middle ear bones), the inferred coincident transitions do not constitute evidence for an evolutionary correlation between milk and hair ^2^. This is an example of pseudoreplication if one transition is considered the treatment and the other the response. Evidence would come from replication of the pattern in other parts of the amniote phylogeny. An alternative view is that in the case of a unique series of events, as defined by Darwin’s scenario, and given an *a priori* hypothesis of a functional correlation between hair and milk, this pattern would contribute to a consilience of evidence and therefore should not be ignored ^3^.

Maddison and FitzJohn ^2^ chose the example of the coincident evolution of milk and hair because the idea of a causal connection between these two traits is “ridiculous” and thus exemplifies the folly of using Darwin’s scenario as evidence. But, in fact, there is good evidence that mammary glands are homologous to the apocrine and sebaceous glands associated with hair follicles and that hair provided an early milk-delivery system, as it does in extant monotremes (egg-laying mammals) ^15–17^. The coincident evolution of these traits likely results from both being adaptations to the evolution of endothermy in mammal ancestors, with one trait providing thermal insulation and the other providing an efficient transfer of energy and nutrients from a mother to her fast-growing altricial offspring ^18^. Hair, mammary glands, and endothermy may have evolved together during the Late Triassic Period (237-201 Ma) in the Mammaliamorpha ^19,20^, preceding the origin of mammals, 180-200 million years ago (Ma) ^21,22^ (Fig. 1). The other trait often mentioned as characteristic of mammals, three middle-ear bones, may also be related functionally to hair and endothermy. The evolution of the mammalian middle-ear ossicles represents an independent origin of increased auditory acuity in amniotes and, together with the other traits, may be an adaptation to the body size miniaturisation and nocturnality of the earliest mammals ^18^. Another example of the coincident evolution of traits with plausible functional relationships is endothermy, feathers, and flight in birds. The original function of feathers was likely insulation ^23^, and endothermy and feathers in birds likely originated in their non-avian theropod ancestors in the Jurassic Period (201-143 Ma) ^24,25^. Powered flight using feathers to shape wings likely evolved in Late Jurassic birds ^26^ (Fig. 1). It seems that Darwin was being characteristically pessimistic when cautioning against using inferred coincident evolution as evidence of functional relationships.

**Figure 1.**
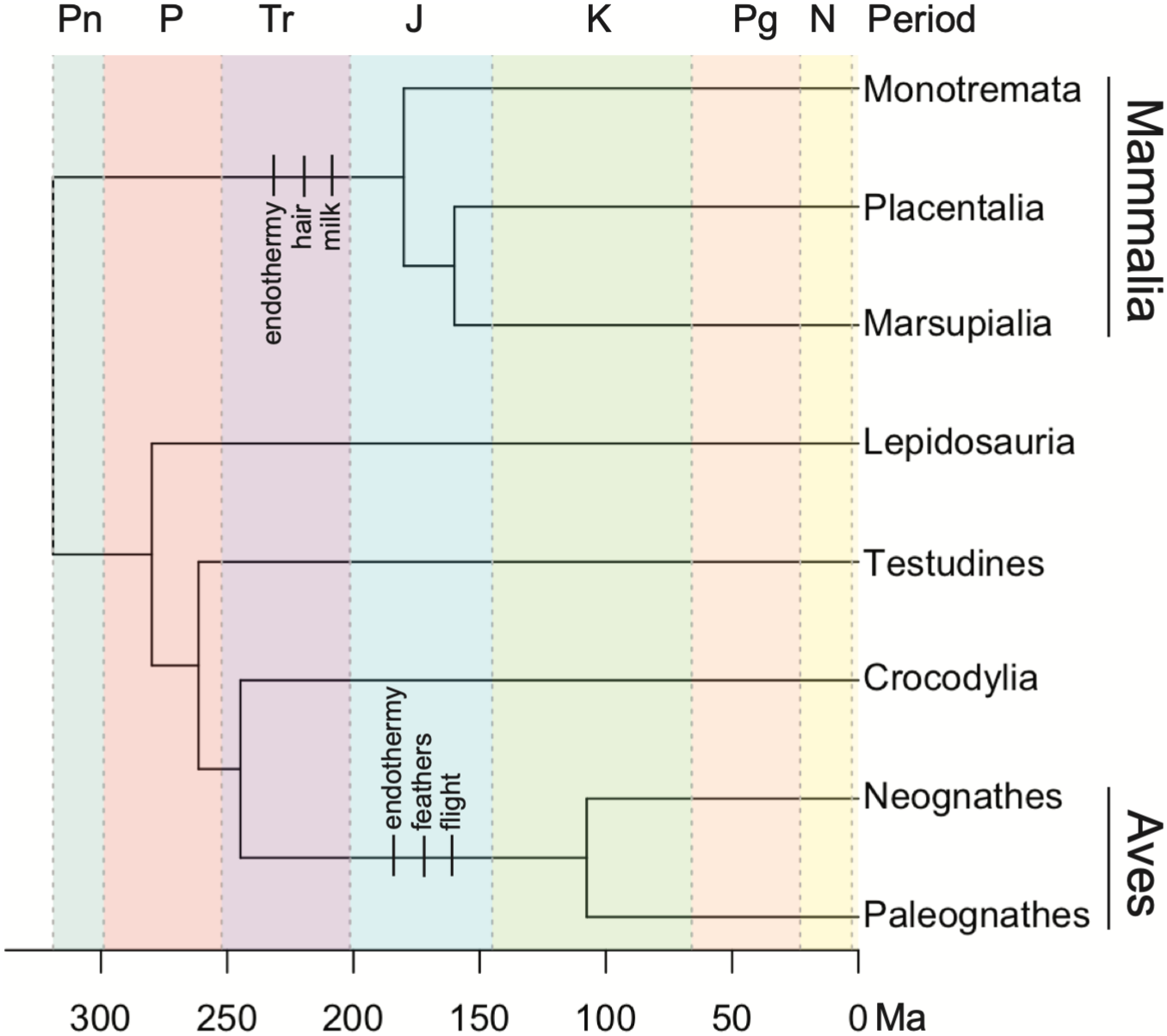
Phylogeny of the extant Amniota indicating the approximate origins of traits characteristic of mammals (Mammalia) and birds (Aves). Geologic Periods are Pennsylvanian, Pn; Permian, P; Triassic, Tr; Jurassic, J; Cretaceous, K; Paleogene, Pg; Neogene, N. Time scale is in millions of years before present (Ma).

Pagel’s method (see Supplementary Material for details) was used here to test the above hypotheses about the evolutionary relationships between endothermy, hair, and milk and between endothermy, feathers, and flight. A time-scaled phylogeny of the major lineages of the amniotes was extracted from the TimeTree database ^22^ (Fig. 1). Lineages within mammals and within birds are incorporated to constrain the branches on which traits are inferred to have evolved. Trait origins are mapped on the phylogeny for illustrative purposes only and do not accurately reflect trait evolution. For example, cetaceans (whales) have lost hair, bats have evolved flight, and some birds have lost flight, but these are ignored. Hypotheses were tested by comparing a dependent model to one in which characters evolve independently, and all transition rates were allowed to differ. There is marginal support for the hypothesis that the evolution of milk is dependent on the evolution of hair (likelihood-ratio test: *LR* = 7.7606, *P* = 0.0206).

However, this support is weakened if the tree is modified by collapsing the three branches for mammals to a single branch (*LR* = 5.2692, *P* = 0.0717). The lack of significance reflects the longer branch on which both transitions occur and thus the greater opportunity for both transitions to occur on the same branch by chance ^1^. Thus, the application of such tests should strive to narrowly define the branches on which transitions are inferred to have occurred to the extent that available fossil and phylogenetic evidence permit the dating of branching events. For example, it may be possible to further constrain the origin of the mammalian traits by including a branch defining the ancestral bifurcating node for the Mammaliamorpha, in the Late Triassic, before the origin of the Mammalia, which coincides with the evolution of endothermy ^19^. Similarly, in birds it may be possible to further constrain the origin of pennaceous feathers with a bifurcation at the node representing the origin of the Pennaraptora in the Early Jurassic ^25^, and the origin of flight by adding a bifurcation at the node representing the origin of the Avialae in the Late Jurassic ^26^.

Further analyses were conducted with the tree with branches for mammals expanded. These show support for the hypothesis that the evolution of flight depends on the evolution of feathers (*LR* = 7.8219, *P* = 0. 0200), but no support for the hypothesis that hair evolved in response to endothermy (*LR* = 4.2882, *P* = 0.1172), because hair does not evolve with endothermy in birds. However, if hair and feathers are reclassified as insulation, then there is support for the hypothesis that insulation evolves in response to endothermy (*LR* = 10.0525, *P* = 0.0066).

## The unreplicated burst scenario

The arguments against the unreplicated burst scenario providing evidence of correlated evolution are that it is a form of pseudoreplication ^1–3^. That is, counting the species within a clade with a particular state in one character when all species in the clade have a single state for a second character constitutes pseudoreplication because the inferred ancestral state transition in the second character represents a single unit of replication of the “treatment”. Thus, this scenario is a more general case of Darwin’s scenario, in which all the species in the clade are counted in support of the hypothesis. The pseudoreplication may be addressed by phylogenetic regression. Alternatively, as describe above for Darwin’s scenario, Pagel’s method may be applied to estimate transition rates. This approach is taken below with a well-defined example of an unreplicated burst, the frequent evolution of eusociality in the haplodiploid insect order Hymenoptera.

### Haplodiploidy and the evolution of eusociality

Hamilton ^27^ hypothesised that the frequent evolution of eusociality in the Hymenoptera was due to haplodiploidy facilitating kin selection for reproductive altruism. He reasoned that the altruism of worker females, which forgo their own reproduction to help their mother, the queen, reproduce, is a consequence of full sisters sharing their father’s haploid genome and thus exhibiting unusually high genetic relatedness. Under this condition, kin selection could favour workers raising closely related sisters that are potential future queens (gynes) over their own offspring. Clearly, this hypothesis requires several conditions in addition to haplodiploidy for eusociality to be favoured, such as monogamy, generation overlap, and maternal behaviour ^27^. Therefore, eusociality would be predicted to evolve when all of these conditions, and possibly others, are met, potentially explaining the frequent but not ancestral evolution of eusociality in the Hymenoptera ^28^. This unreplicated burst of eusociality among insects is evident from comparing inferred transitions to eusociality in the Hymenoptera to those in other insect taxa, such as the diploid cockroach order Blattodea, which contains the other iconic eusocial insects, the termites (Fig. 2). Eusociality has evolved once in the Blattodea, at the origin of termites, but has evolved nine times in the Hymenoptera, with several reversals.

**Figure 2.**
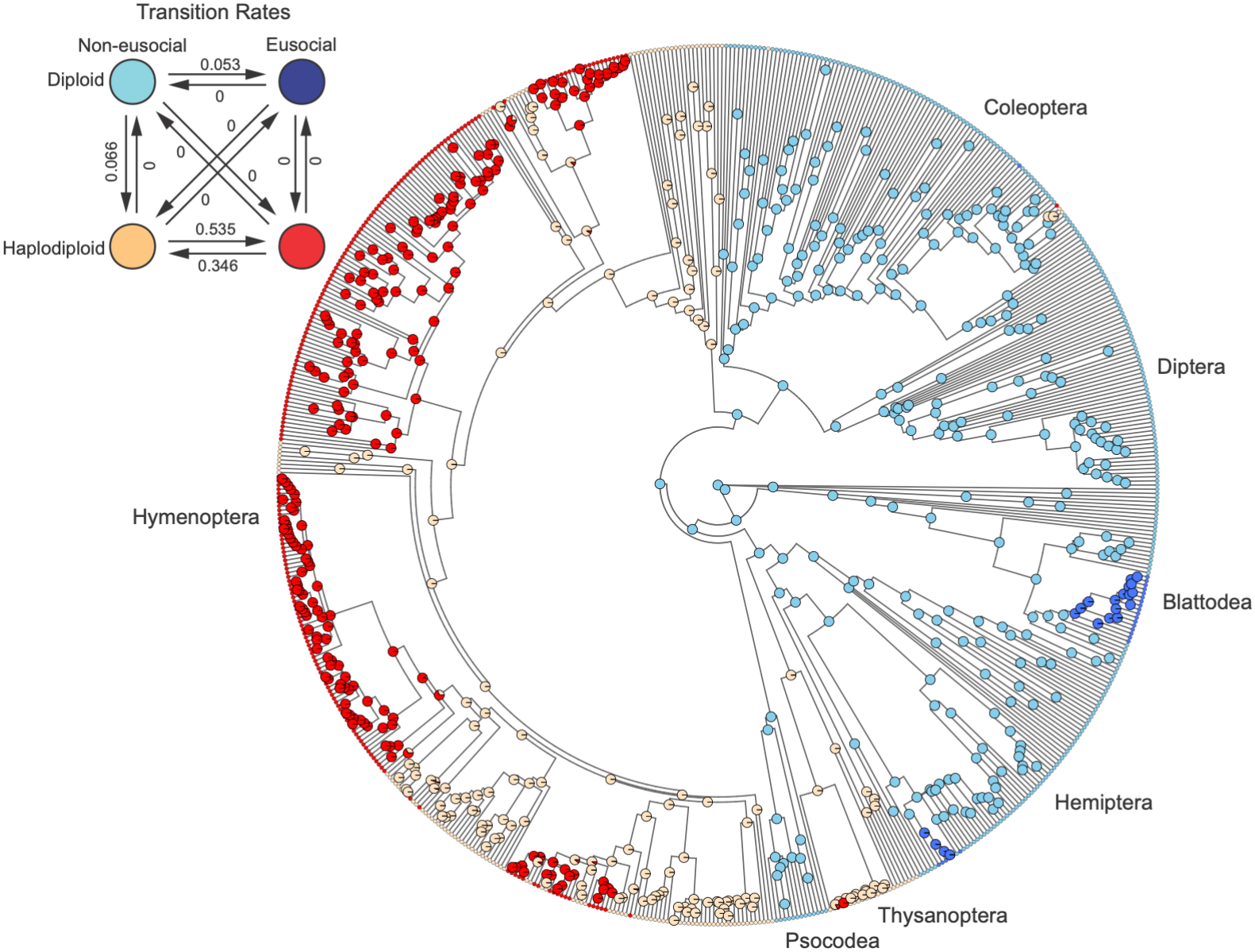
A composite phylogeny of insects showing ancestral state probabilities of ploidy and sociality (pie charts). Sampling was focused on orders with haplodiploid or eusocial species (labelled) and therefore does not reflect the known species diversity across insects. Estimated transition rates between states of ploidy and sociality for the phylogeny (upper left) were used to estimate ancestral state probabilities. See Supplementary Material for methods.

However, for haplodiploidy to favour eusociality requires that workers raise more gynes than drones (males), since with equal sex allocation, a worker is as related *on average* to her brothers and sisters as she would be with diploidy ^29^. Thus, for haplodiploidy to favour eusociality requires some mechanism that selects for biased sex allocation ^30–32^. Alternatively, haplodiploidy may play no role and monogamy may be sufficient to favour eusociality in the presence of generation overlap and maternal behaviour. This is because the daughters of a single singly mated queen are as related to their siblings as they are to their own offspring, and thus if a worker is able to raise more siblings than offspring, kin selection may favour reproductive altruism ^33,34^. The requirement for haplodiploidy is also doubtful because the vast majority of the haplodiploid Hymenoptera are not eusocial, and although eusociality has evolved in other haplodiploid insect taxa, such as some beetles and thrips, it has also evolved in diploid taxa, such as termites, one species of beetle, and aphids ^35^. Thus, haplodiploidy is clearly neither necessary nor sufficient for the evolution of eusociality.

Two recent studies have tested the haplodiploidy hypothesis with insects using large datasets and a species-level phylogeny. Suresh and Linksvayer ^6^ used Pagel’s method to show that eusociality evolves at a higher rate in haplodiploid taxa, providing evidence in support of the hypothesis. In contrast, Bonifacii, et al. ^5^, using mainly phylogenetic regression methods, found no evidence in support of the hypothesis. They argue that previous support for the hypothesis is the result of applying Pagel’s method to a phylogeny with pseudoreplication of transitions to eusociality in the Hymenoptera.

#### Insect phylogeny

Both studies, like most comparative studies, are limited by the content and accuracy of the phylogeny. Both studies use a species-level phylogeny of insects species ^36^. However, both this phylogeny and an update ^37^, both based primarily on DNA barcode data, disagree with the generally accepted relationships among orders ^38,39^ and among families of the Hymenoptera ^40,41^. Therefore, to investigate the effect of the unreplicated burst of eusociality in the Hymenoptera on tests of the haplodiploidy hypothesis, a composite phylogeny of insects was generated. This phylogeny was constructed by grafting dated species-level phylogenies of orders on to a dated backbone phylogeny of insect orders, thus providing a balance between the inclusion of a large number of species and agreement with accepted phylogenetic relationships (see Supplementary Material). The resulting tree contains 659 species for which the necessary data on ploidy and sociality are available (see below).

#### State transition rates

Transition rates between the four states of the combined character ploidy/sociality were estimated for the composite phylogeny using data on ploidy and sociality from Bonifacii, et al. ^5^ (Fig. 2) (see Supplementary Material). These rates show that starting from a diploid non-eusocial insect ancestor, eusociality evolves either in diploid lineages or after a lineage has transitioned to haplodiploidy, but never directly to haplodiploid eusociality. This pattern is consistent with the haplodiploidy hypothesis: the transition rate to eusociality is 10 times higher for haplodiploid lineages than for diploid lineages. Although, this is not a formal test of the hypothesis, it does emphasise that there is no issue with pseudoreplication; transition rates are estimated from the data contingent on the phylogeny and then used to infer state probabilities of internal nodes of the phylogeny.

Furthermore, the pattern of an unreplicated burst, as seen for the evolution of eusociality in the Hymenoptera, is expected when there is a strong dependence of the rate of state transition in one character on the state of the other. This may be demonstrated by using the transition rates for states of ploidy/sociality in insects (Fig. 2) to simulate character state evolution on a simulated phylogeny (Fig. 3; see Supplementary Information). As for insects, the inferred character evolution shows rare transitions to eusociality in diploid and haplodiploid lineages and an unreplicated burst of eusociality in a haplodiploid lineage.

**Figure 3.**
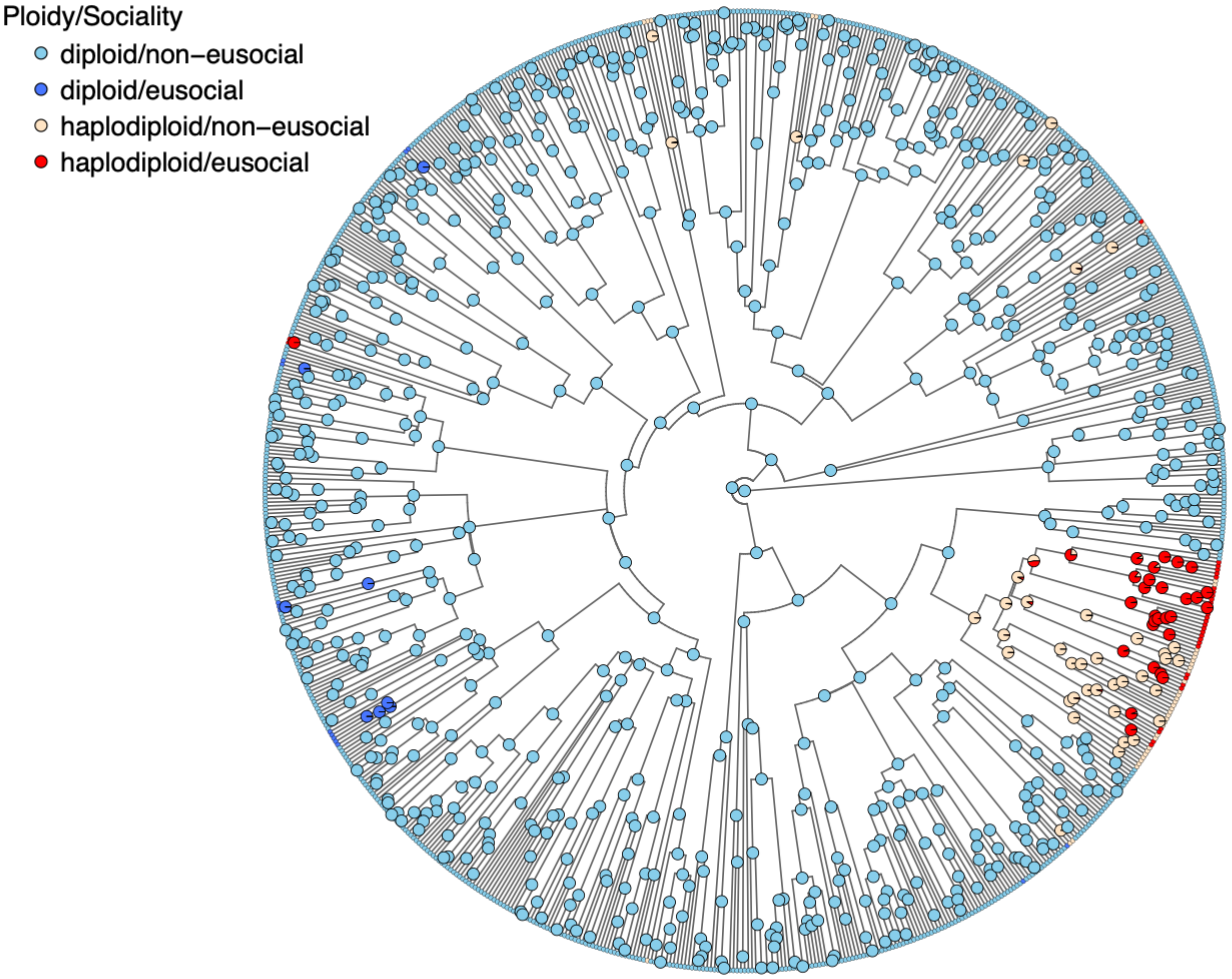
Simulated character state evolution for ploidy and sociality on a simulated tree with 800 taxa.

#### Testing correlated evolution

Pagel’s method was then used to formally test the haplodiploidy hypothesis. This test shows that the rate of transition to eusociality is higher for haplodiploid lineages than for diploid lineages (Fig. 4), consistent with the previous study ^6^. Transitions to eusociality in haplodiploid lineages occur at 10 times the rate in diploid lineages (*LR* = 17.3215, *P* = 1.733 × 10^−4^), as seen when estimating transition rates for the combined character ploidy/sociality (Fig. 2). Importantly, this pattern remains even when the Hymenoptera are excluded from the analysis (Fig. 4). Without the Hymenoptera, transition to eusociality in haplodiploid lineages occurs at 206 times the rate in diploid lineages (*LR* = 17.9971, *P* = 1.236 × 10^−4^). This result cannot be explained by evolutionary bursts of eusociality in other taxa, as the only other taxon with multiple origins of eusociality is the aphids (Aphididae), which are diploid. Therefore, the unreplicated burst of eusociality in the Hymenoptera is not responsible for the higher rate of transition to eusociality in haplodiploid lineages in the insects.

**Figure 4.**
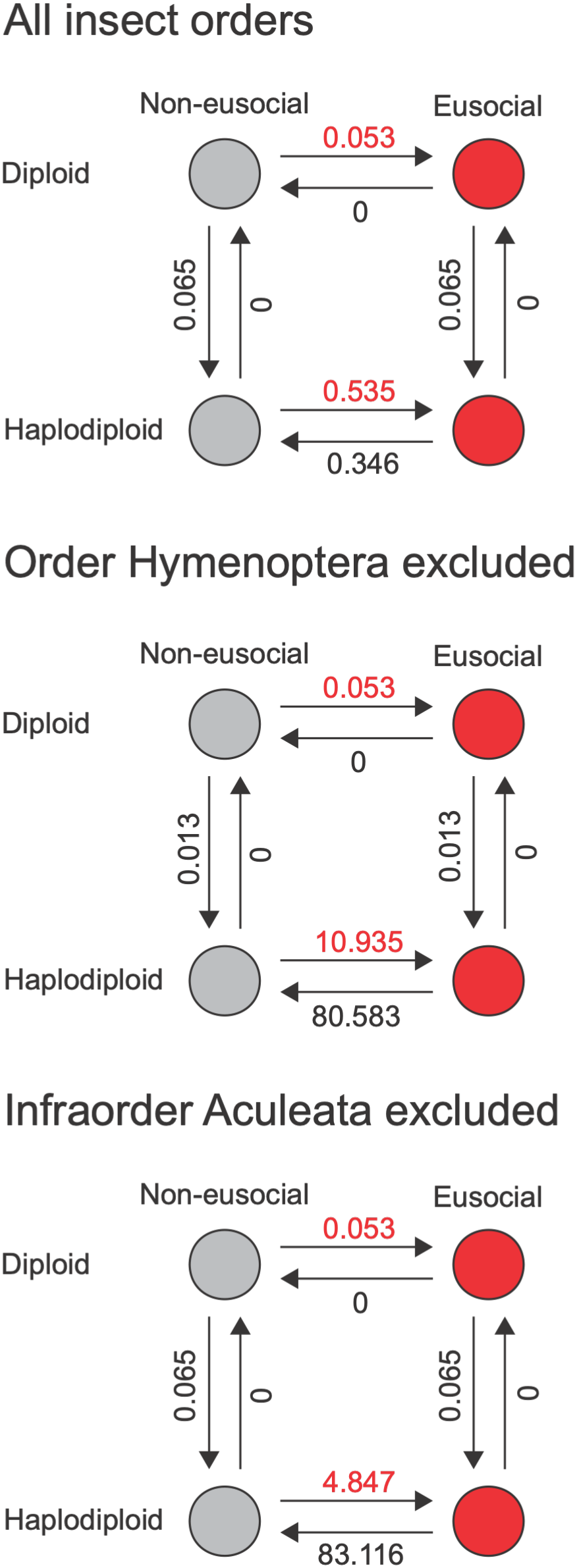
Evolutionary transition rates to eusociality (red) contingent on ploidy.

A recent study also shows that the rate of transition to eusociality is higher for the aculeate Hymenoptera (stinging wasps, ants, and bees) than for other haplodiploid taxa or for diploid taxa ^7^. This is expected since the Aculeata contains all eusocial hymenopteran species. However, the higher transition rate in the Aculeata does not explain the relationship between haplodiploidy and eusociality in insects. Although excluding the Aculeata biases the test against the haplodiploidy hypothesis because the clade is identified by virtue of containing all the eusocial Hymenoptera, the present analysis was repeated without the Aculeata to confirm the strength of the relationship. Now, applying Pagel’s method shows that the rate of transition to eusociality is 91 times higher for haplodiploid lineages (Fig. 4; *LR* = 15.5255, *P* = 4.253 × 10^−4^). Thus, it may be stated categorically that what is phylogenetic pseudoreplication for regression methods and other methods that count events has no effect on Pagel’s method of estimating and comparing state transition rates.

## Concluding remarks

Regression methods and other statistical methods that count events are biased by pseudoreplication. Phylogenetic regression solves this problem for phylogenetic covariation among continuous data. However, for discrete variables, phylogenetic regression does not utilise phylogenetic information in the form of character state transition rates. This requires methods such a Pagel’s continuous-time Markov chain model for estimating transition rates contingent on a phylogeny. Such approaches are not subject to phylogenetic pseudoreplication because they do not count events. Rather, rates are estimated based on inferred state probabilities for internal nodes of a tree. That the concept of phylogenetic pseudoreplication is not relevant to this approach is demonstrated here empirically by applying the Pagel’s method to examples of both Darwin’s scenario and the unreplicated burst scenario. Applying Pagel’s method to the long-standing question of the role of haplodiploidy in the evolution of eusociality shows that transition rates to eusociality are much higher for haplodiploid lineages than for diploid lineages and that this pattern is not caused by the unreplicated burst of eusociality in the Hymenoptera.

The only technical argument that has been levelled against Pagel’s method is that it does not permit states in both characters to change simultaneously ^3,4^. The criticism is that the method assumes the state of one of character changes first along a branch, biasing the test toward detecting dependence in the case of Darwin’s scenario, where the state of the other character is inferred to change on the same branch. Grundler ^42^ addressed this criticism directly by developing a similar model in which states in both characters may change simultaneously, but which requires that the transition rates between states for the two characters are equal. Grundler found that although the model detects correlation when a change in one character is always coupled to a change in the other across a phylogeny, the model still detects correlated evolution for both Darwin’s scenario and the unreplicated burst scenario. Grundler concludes that there is no flaw in Pagel’s method; the two models just test different hypotheses. Grundler’s model tests for simultaneous changes and Pagel’s tests for dependent changes.

Therefore, there is no crisis in the detection of correlated evolution in discrete characters. Pagel’s method performs as intended: to test the hypothesis that state transition rates in one character depend on the state of another. The concern that Darwin’s scenario and the unreplicated burst scenario bias Pagel’s method to support the hypothesis is unfounded.

