## Supplementary Material for "The “Crisis” in Detecting Correlated Evolution in Discrete Characters"

#### Composite insect phylogeny

To obtain a species-level phylogeny of insects that retains established relationships among taxa, a composite phylogeny was created by grafting dated species-level phylogenies of orders onto a dated order-level backbone phylogeny of insects. Since the phylogenies are dated, subtrees could be grafted on to the backbone and retain their branch lengths, resulting in an ultrametric tree. Grafting was accomplished using the *bind.tree* function of the R (R Core Team 2026) package ape (Paradis and Schliep 2019). Undated trees with branch lengths in units of substitutions per molecular site were dated using overlapping dated nodes in the backbone tree using molecular dating by penalised likelihood and maximum likelihood as implemented by the *chronos* function in ape. All available models of substitution rate variation among branches were tested and the model with the lowest $\phi$IC (Paradis 2013) was used. When grafting a subtree onto a backbone tree, if the subtree was older than the corresponding clade in the backbone tree, the branch lengths of the subtree were reduced proportionally to match the age of the clade in the backbone tree.

The composite tree was used in combination with data on ploidy and sociality in insects (Bonifacii et al. 2026) to test the hypothesis that haplodiploidy favours the evolution of eusociality. Therefore, the trees used were pruned and grafted to contain only species in the dataset. To maximise the overlap between the tree and the dataset, additional species in the dataset not in a tree were added to the root of their congeneric clade in the tree and their terminal branches extended to the present, maintaining ultrametricity. This was accomplished using the function *add.species.to.genus* in the R package phytools (Revell 2024). To prevent artificial branch lengths and polytomies, only one congeneric species was added to each genus clade in a tree that did not already have matching species in the data (subsequently all species except the matching species were deleted from the tree).

Taxonomic harmony between trees and the dataset was achieved by using the accepted species name in the Global Biodiveristy Information Facility (GBIF.org 2026). The database was searched using the function *name_backbone_checklist* in the R package rgbif (Chamberlain et al. 2023). Numbers of species referred to in trees (after omitting outgroups) and in the data are those with unique accepted species names.

##### Class Insecta (insects)

A dated phylogeny of the subphylum Hexapoda (Misof et al. 2014), containing 133 species, was used as a backbone tree to which trees of insect orders were grafted. The backbone tree contains 40 species matched to the data, and 22 added congeneric species, for a total of 62 species in a tree comprising the class Insecta (insects). The final grafted tree of insects contains 659 species (Fig. S1). The following orders were grafted to this backbone.

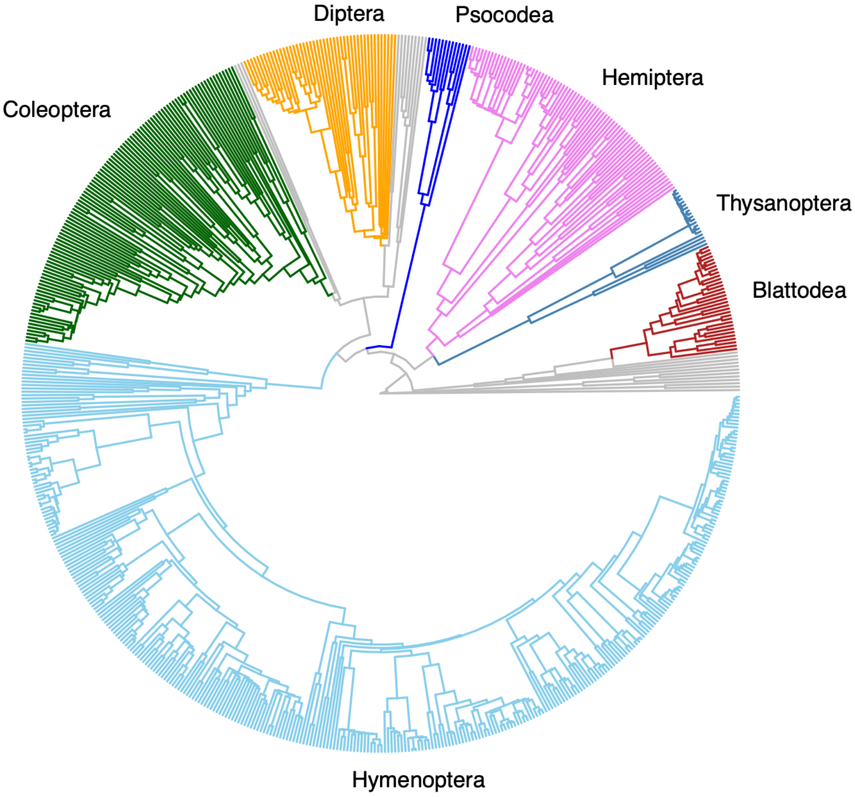


Figure S1. Composite phylogeny of the insects. Orders containing haplodiploid or eusocial species are coloured and labelled.

### Order Hymenoptera (sawflies, wasps, ants, and bees)

A dated phylogeny of the Hymenoptera (Peters et al. 2017), with 169 species, was used as a backbone onto which trees of bees, ants, and vespid wasps were grafted. The backbone tree contains 29 species matched in the dataset, and 32 added congeneric species, for a total of 61 species. The final grafted hymenopteran tree contains 343 species matched with the dataset.

#### Clade “Anthophila” (bees)

A dated phylogeny of bees (Henríquez-Piskulich et al. 2024), with 4497 species was used. One hundred and eighty of these species were matched to the data; there were no congeneric species to add.

#### Family Formicidae (ants)

A dated phylogeny of ants (Borowiec et al. 2025), containing 276 species was used. Forty-seven species were matched to the data, and 47 congeneric species were added, for a total of 94 species.

#### Family Vespidae (paper wasps)

An undated phylogeny of vespid wasps (Piekarski et al. 2018), containing 138 species was used. The phylogeny was dated using five overlapping dated nodes across the

Hymenoptera backbone tree (Peters et al. 2017). Twenty-three species were matched to the data, and 12 congeneric species were added, for a total of 35 species.

#### Order Blattodea (cockroaches and termites)

A dated phylogeny of cockroaches and termites (Evangelista et al. 2019), containing 45 species was used as a backbone onto which a more detailed phylogeny of termites was grafted. The backbone tree has 12 species matched to the data and 7 added congeneric species, for a total of 19 species. The final grafted tree contains 32 species matched to the data.

##### Infraorder Isoptera (termites)

An undated phylogeny of termites (Liu et al. 2025), containing 45 species, was dated using 6 overlapping dated nodes from the backbone Blattodea tree. Eight species were matched to the data, and 10 congeneric species were added, for a total of 18 species.

#### Order Diptera (flies)

A dated family-level phylogeny of flies (Wiegmann et al. 2011), with 131 recognised families, was used as a backbone to which a tree of gall midges and fungus gnats was grafted. The backbone tree was converted to a species-level tree by replacing each family with a single species from each genus in the family used to construct the tree. This produced a tree with 189 species. Twenty-five of these species matched the data, and 20 congeneric species were added, for a total of 45 species. To prevent polytomies, only a single species per family was retained, giving 37 species in total. The final grafted tree contains 46 species.

##### Superfamily Sciaroidea (gall midges and fungus gnats)

A dated phylogeny of gall midges and fungus gnats (Lim et al. 2024), containing 304 species, was used. However, only 4 species matched the data, and 7 congeneric species were added, giving a total of 11 species. Eight of these species are haplodiploid.

#### Order Coleoptera (beetles)

A dated genus-level phylogeny of beetles (Cai et al. 2022), containing 334 genera, was used as a backbone tree to which a tree of weevils was grafted. Seventy-six congeneric species from the dataset were added to the backbone tree, replacing genera. The final grafted tree contains 105 species.

##### Superfamily Curculionoidea (weevils)

A dated phylogeny of weevils (Shin et al. 2018), with 60 species, was used as a backbone tree to which trees of bark beetles were grafted. Ten species of the backbone weevil tree were matched in the data, and 9 congeneric species were added, for a total of 19 species. The final grafted tree contains 33 species.

###### *Subfamily Platypodinae (bark beetles)*

A dated phylogeny of platypodine bark beetles (Jordal 2015), containing 75 species, was used. Only 3 species were matched to the data, including the eusocial species *Austroplatypus incompertus*.

###### *Subfamily Scolytinae (bark beetles)*

A dated phylogeny of scolytine bark beetles (Ferreira et al. 2026), containing 85 species, was used. Fifteen species were matched to the data, and 8 congeneric species were added. The species *Xyleborinus saxesenii*, the only eusocial scolytine in the dataset, was grafted to the tree as the sister to the clade *Xyleborus* + *Anisandrus* (Cognato et al. 2026), for a total of 24 species.

#### Clade “hemipteroid insects” (lice, thrips and true bugs)

A dated phylogeny of hemipteroid insects (Johnson et al. 2018), containing 191 species, was used as a backbone tree to which trees of lice, thrips, and hemipteran families were grafted. The backbone tree has 38 species matched to the data and 29 added congeneric species, for a total of 67 species. The final grafted tree contains 127 species.

##### Order Psocodea (lice)

A dated phylogeny of lice (De Moya et al. 2021), containing 105 species, was used. Seven species were matched to the data, and 6 congeneric species were added. In addition, 3 species of the haplodiploid book louse genus *Liposcelis*, present in the tree but not in the data, were kept in the tree, giving a total of 16 species.

##### Genus *Kladothrips* (Order Thysanoptera) (thrips)

A dated phylogeny of the thrips genus *Kladothrips* (McLeish et al. 2007), containing 17 species, was used. This genus contains the eusocial thrips. Fifteen species were matched with the data, and no additional congeneric species could be added.

##### Family Aphididae (aphids) (Order Hemiptera) (true bugs)

An undated phylogeny of aphids (Jousselin et al. 2024), containing 87 species, was used. The phylogeny was dated using 17 overlapping nodes in an earlier dated phylogeny of aphids (Rebijith et al. 2017). Nine species were matched with the data, and 14 congeneric species were added, for a total of 23 species.

##### Superfamily Coccoidea (scale insects) (Order Hemiptera) (true bugs)

A dated phylogeny of scale insects (Deng et al. 2025), containing 62 species, was used. Fourteen species matched the data, and 3 congeneric species were added, for a total of 17 species.

##### Family Aleyrodidae (whiteflies) (Order Hemiptera) (true bugs)

A dated phylogeny of whiteflies (Santos-Garcia et al. 2020), containing 26 species, was used. One species matched the data, and 3 congeneric species were added, for a total of 4 species.

### Data on ploidy and sociality in insects

The data on ploidy (diploidy and haplodiploidy) and sociality (eusociality and non-eusociality) for insects are from (Bonifacii et al. 2026). Haplodiploidy is defined as due to arrhenotokous parthenogenesis (Heimpel and Boer 2008), in which haploid eggs develop into males. The traditional definition of eusociality is used: reproductive division of labour, cooperative brood care, and overlapping generations (Wilson 1971; Michener 1974).

### Ancestral state reconstruction

Ancestral states of ploidy (haplodiploid or diploid) and sociality (eusocial or non-eusocial) were reconstructed on the composite tree of insects. Ancestral states for all four possible state combinations of ploidy and sociality were reconstructed by first estimating transition rates between state combinations using the function fitMk in the R package phytools. All rates were allowed to differ, and the state of the root node was set to diploid/non-eusocial. Then marginal probabilities of ancestral states (empirical Bayes posterior probabilities), conditioned on the transition rates model, were estimated for internal nodes of the phylogeny using the function *ancr* in phytools.

### Testing correlated evolution

The method of Pagel (1994) was used to test for correlated evolution in discrete characters. The method was implemented with the *fitPagel* function in R package phytools. Option settings were method = “fitMk” and model = “ARD” and sociality was set as dependent on ploidy. Phylogeny branch lengths were rescaled to a root age of 1 to avoid errors in estimating rates that are too low (Pagel and Meade 2006).

### Simulating character state evolution

The evolution of states of ploidy and sociality were simulated on a simulated phylogeny. The phylogeny was simulated with a pure birth process using the phytools function *pbtree*. Character states for the taxa in the tree were simulated with the phytools function *sim.Mk* using the transition probabilities for ploidy and sociality in the insects and setting the root states as diploid and non-eusocial. State transition rates and ancestral states were then inferred for the simulated tree as described above.
